# Salivary free amino acid profiles in oral squamous cell carcinoma: An exploratory case–control study

**DOI:** 10.64898/2026.12.14.774084

**Authors:** Dipayan Mojumder, Mamudul Hasan Razu, Md. Mehedi Hasan, Minhazul Islam, Salma Akter Mou, Sonia Akter, Mahmuda Akter, Mala Khan, Satabdi Paul, M Samia Islam, Mahfuza Al Fidda, Khursheda Akhtar, Ahmed Ullah Shuvo

**Affiliations:** Department of Oral and Maxillofacial Surgery, Dhaka Dental College, Dhaka, Bangladesh; Bangladesh Reference Institute for Chemical Measurements (BRiCM), Dhaka, Bangladesh; Department of Oral and Maxillofacial Surgery, Bangladesh Medical University (BMU), Dhaka, Bangladesh; Directorate General of Health Services (DGHS), Mohakhali, Dhaka, Bangladesh; Square Hospital Ltd. Dhaka, Bangladesh; National Institute of Preventive and Social Medicine (NIPSOM), Mohakhali, Dhaka, Bangladesh; Innoclin Research, Dhaka, Bangladesh

## Abstract

We compared salivary free amino acid concentrations in 34 patients with histopathologically confirmed oral squamous cell carcinoma and 29 healthy controls in Bangladesh. Six amino acids were quantified in unstimulated whole saliva by liquid chromatography–tandem mass spectrometry. We compared groups and evaluated a five-amino-acid index derived in the same cohort. Proline, valine, phenylalanine, isoleucine and leucine concentrations were higher in cases than in controls (all p < 0.01). Lysine concentrations did not differ significantly (p = 0.624). The area under the receiver operating characteristic curve was 0.796 for the index and 0.783 for valine alone. The paired difference was 0.012 (95% confidence interval −0.080 to 0.105, p = 0.797). The bootstrap optimism-corrected area under the curve for the index was 0.795. The index showed moderate discrimination in this exploratory cohort. Differences in oral habits and hygiene, the predominance of advanced disease (32 of 34 cases) and the absence of external validation limit clinical interpretation. Whether the profile is informative in early-stage disease remains unknown.

## Introduction

Oral squamous cell carcinoma (OSCC) accounts for nearly 90% of malignancies arising in the oral cavity and remains a major public health burden worldwide [1,2]. The burden is particularly high in South and South-East Asian countries, where tobacco smoking, smokeless tobacco use, and betel quid chewing contribute substantially to oral carcinogenesis [2,3]. Additional risk factors include alcohol consumption, low socioeconomic status, poor oral hygiene, nutritional deficiency, human papillomavirus infection, Candida colonization, and genetic susceptibility [3–5]. Clinically, OSCC may present as a non-healing ulcer, indurated mucosal lesion, exophytic growth, erythroplakia, leukoplakia, or mixed red–white lesion. Because early lesions may be painless or clinically subtle, many patients present at advanced stages, resulting in poorer treatment outcomes and survival [6,7].

Incisional biopsy followed by histopathological examination remains the diagnostic gold standard for OSCC diagnosis [8,9]. However, biopsy is invasive, technique-sensitive, and may be difficult in posterior oral lesions, patients with restricted mouth opening, or individuals with limited access to specialist oral and maxillofacial services. These limitations have encouraged investigation of adjunctive, non-invasive diagnostic approaches that could support risk stratification, clinical triage, and early referral, particularly in high-burden settings. Saliva is an attractive diagnostic biofluid because it can be collected non-invasively, repeatedly, and at low cost. It contains proteins, enzymes, nucleic acids, metabolites, and small molecules derived from local oral tissues, oral microbiota, inflammatory exudate, and systemic circulation through diffusion, ultrafiltration, and active transport mechanisms [10,11]. Therefore, salivary biomarker analysis has gained increasing attention for oral cancer detection and monitoring [12,13].

Metabolic reprogramming is a recognized feature of cancer biology. Tumor cells alter nutrient uptake and metabolic pathway utilization to support proliferation, biosynthesis, redox balance, energy production, and survival under stress [14,15]. Amino acids are central to this process because they serve as substrates for protein synthesis, carbon and nitrogen metabolism, nucleotide synthesis, antioxidant defense, and cell-signaling pathways [14–16]. Altered amino acid profiles have been reported in cancer patients, suggesting that amino acid dysregulation may reflect tumor-related metabolic adaptation rather than nutritional status alone [17]. In OSCC, salivary free amino acids may be particularly relevant because saliva directly interacts with the tumor surface, surrounding mucosa, inflammatory microenvironment, oral microbiota, and local tissue breakdown products [12,13].

Previous salivary metabolomic studies have demonstrated altered metabolite and amino acid profiles in oral cancer. Sugimoto et al. identified cancer-specific salivary metabolomic profiles in patients with oral, breast, and pancreatic cancers using mass spectrometry-based approaches [18]. Ohshima et al. reported altered salivary metabolic profiles among Japanese patients with OSCC [19]. Lohavanichbutr et al. showed that salivary metabolite profiling could distinguish patients with oral cavity squamous cell carcinoma from normal controls [20]. Reddy et al. also reported altered salivary amino acid profiles among OSCC patients using high-performance liquid chromatography [21]. Collectively, these findings support the biological and diagnostic relevance of salivary metabolomics, although differences in population characteristics, oral habits, tumor stage, sample processing, and analytical platforms may influence metabolite patterns [12,13,17].

Ultra-performance liquid chromatography coupled with tandem mass spectrometry (UPLC–MS/MS) provides high analytical sensitivity, specificity, and throughput for targeted metabolite quantification. Compared with conventional chromatographic methods, LC–MS/MS enables selective detection of analytes in complex biological matrices using optimized precursor–product ion transitions and multiple reaction monitoring. This makes it suitable for quantifying salivary free amino acids, where concentrations may be influenced by oral inflammation, dietary exposure, microbial activity, tumor metabolism, and systemic metabolic factors [22–24].

Despite growing interest in salivary metabolomics, evidence on salivary amino acid profiling in OSCC remains limited in South Asian populations, and Bangladesh-specific data are particularly scarce. This evidence gap is important because Bangladesh has a high burden of tobacco- and betel quid-associated oral cancer, and population-specific exposures may influence the salivary metabolic signature. The innovation of the present study lies in its Bangladesh-based evaluation of selected salivary free amino acids in histopathologically confirmed OSCC using a validated UPLC–MS/MS platform. This study aimed to compare salivary concentrations of proline, valine, phenylalanine, isoleucine, leucine, and lysine between OSCC cases and healthy controls and to explore how well individual amino acids and a composite index distinguished the two groups within this cohort.

## Materials and methods

### Ethical considerations and consent to participate

This study was conducted in accordance with the ethical principles of the Declaration of Helsinki. Ethical approval was obtained from the Institutional Review Board of Bangladesh Medical University, Dhaka, Bangladesh (IRB Reg. No. BSMMU/MU/2021/7214). All participants were informed about the study objectives, procedures, potential risks, benefits, voluntary participation, confidentiality, and their right to withdraw at any stage without affecting their treatment or care. Written informed consent was obtained from all participants before enrollment.

### Study design, setting, and participants

This case–control study was reported according to the STROBE statement [25] and was conducted over a 15-month period from December 2020 to February 2022 at Bangladesh Medical University and Dhaka Dental College Hospital. Analytical procedures were performed at the Bangladesh Reference Institute for Chemical Measurements (BRiCM). A total of 110 potentially eligible individuals were initially approached; however, because of COVID-19–related restrictions, difficulty in arranging hospital visits, and limited LC–MS/MS laboratory capacity, 63 participants were finally recruited. These included 34 histopathologically confirmed OSCC cases and 29 clinically healthy controls. Cases were adult patients with newly diagnosed, histopathologically confirmed oral squamous cell carcinoma. Healthy controls were adults without clinically detectable oral lesions, known malignancy, or severe active periodontal disease. Participants were recruited using a convenience sampling technique because of pandemic-related restrictions and the limited availability of advanced analytical facilities.

### Eligibility criteria

Eligible OSCC cases were adults with clinically suspicious oral lesions subsequently confirmed as oral squamous cell carcinoma by histopathological examination. Controls were clinically healthy volunteers without oral mucosal lesions or known malignancy. Participants with severe active periodontal disease, active systemic infection, recent major oral surgery, or inability to provide adequate saliva samples were not enrolled. Written informed consent was obtained from all participants before enrollment.

### Clinical data collection and variable definitions

Demographic and clinical information was collected using a structured data collection sheet. Recorded variables included age, sex, socioeconomic status, educational status, comorbidity status, oral habit status, oral hygiene status, tumor site, type of growth, tumor size category, nodal status, and clinical stage. Oral habit status was categorized as no habit, betel quid chewing, smoking only, or combined betel quid chewing and smoking. Betel quid chewing was defined as self-reported regular chewing of betel quid with or without tobacco, while smoking was defined as current or previous regular cigarette or bidi smoking. Comorbidity status was recorded as present or absent based on clinical history. Diabetes-specific analysis was not performed because diabetes mellitus was not separately and reliably coded in the available dataset. Oral hygiene status was assessed clinically and recorded in the data collection sheet. Poor oral hygiene was defined by visible tooth staining and periodontal pocket depth greater than 3 mm, according to the criteria used in the original clinical assessment.

### Periodontal assessment and oral prophylaxis

All participants underwent oral examination before saliva collection. Routine oral prophylaxis/scaling was performed according to institutional clinical protocol where indicated before saliva sampling. Participants with severe active periodontal disease were not enrolled. However, formal periodontal staging and grading, detailed subgingival scaling status, and periodontal treatment response were not systematically recorded. Therefore, periodontal inflammation was considered a potential residual confounder and was addressed in the interpretation of findings.

### Incisional biopsy for OSCC patients

Patients presenting with clinically suspicious oral lesions were evaluated for incisional biopsy. As part of the institutional protocol during the COVID-19 pandemic, suspected cases first underwent RT-PCR testing for SARS-CoV-2. Only individuals with a confirmed negative result within 24 hours proceeded with further clinical procedures. Following routine oral prophylaxis where indicated, patients were referred to the Department of Minor Oral Surgery for incisional biopsy under local anaesthesia and strict aseptic conditions.

Tissue samples were collected from the most clinically suspicious area of each lesion and immediately preserved in 10% neutral buffered formalin. Specimens were transported to the histopathology laboratory for microscopic examination. Histopathological reports were obtained for each patient, and confirmed OSCC cases were included in the final analysis. Representative histology is shown in Fig 1.

**Fig 1.**
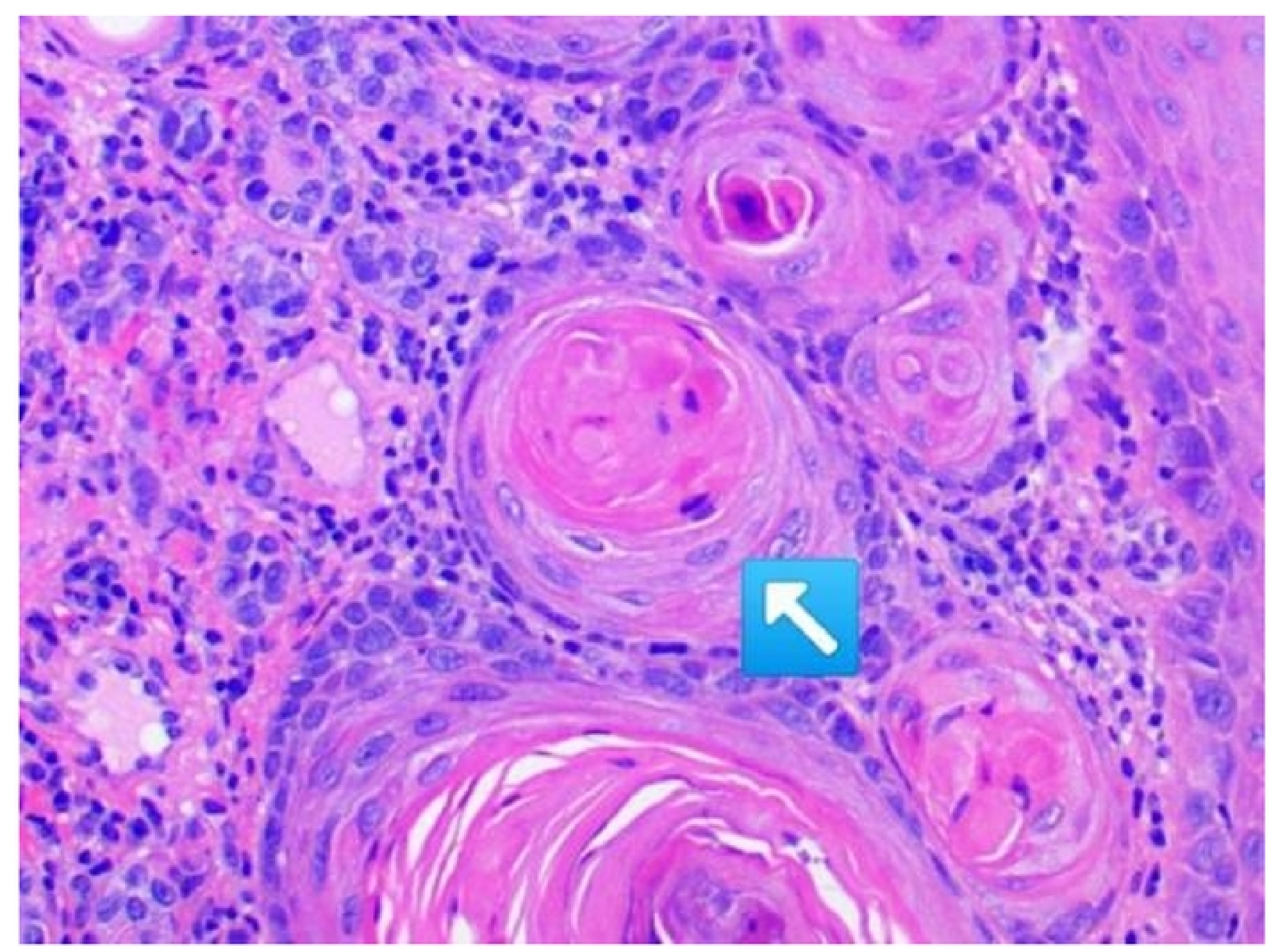
Histopathology of oral squamous cell carcinoma. Hematoxylin and eosin staining shows epithelial pleomorphism, hyperchromasia and keratin pearls (arrow), ×100.

### Saliva collection and sample preparation

Unstimulated whole saliva samples were collected under standardized pre-analytical conditions. Participants were instructed to refrain from eating or drinking, except water, for at least 2 hours before sample collection.

Saliva was collected in the morning between 9:00 and 11:00 a.m. Participants rinsed their mouth with water, waited for 10 minutes, sat upright with the head slightly tilted forward, and expectorated at least 5 mL of unstimulated saliva into a calibrated sterile collection tube.

Collected samples were immediately maintained in a 2–8°C cold-chain system and transported to BRiCM. Upon arrival, each sample was centrifuged at 10,000 rpm for 10 minutes at 4°C to remove insoluble debris, food particles, and cellular components. The clear supernatant was aliquoted and stored at −80°C until biochemical analysis.

For LC–MS/MS preparation, 400 µL of thawed saliva was mixed with 800 µL of acetonitrile in a 2.0-mL Eppendorf tube, vortexed for 1 minute for protein precipitation, and allowed to stand for 15 minutes. The mixture was centrifuged at 10,000 rpm for 20 minutes at 4°C. The final supernatant was filtered through a 0.22 µm syringe filter to obtain a particle-free extract suitable for LC–MS/MS analysis.

### Reagents and materials

Acetonitrile, methanol, and tetrahydrofuran (≥99%, LC–MS grade) were obtained from Honeywell, USA. Ultrapure water (18.2 MΩ·cm) was produced using an in-house Milli-Q purification system. Formic acid (≥98%) and ammonium formate (≥98%) were purchased from Merck, Germany. A mixed amino acid stock standard containing the target analytes was prepared in ultrapure water. Working standards were freshly prepared before analysis by serial dilution of the stock solution using a 75:25 (v/v) acetonitrile–water mixture. All reagent solutions were stored at 4°C in amber glass vials until use.

### Salivary free amino acid analysis by LC–MS/MS

Salivary free amino acids were analyzed using a Shimadzu LCMS-8050 ultra-fast liquid chromatography system equipped with a triple-quadrupole mass spectrometer and an electrospray ionization source. The system consisted of binary pumps, an autosampler, an online degassing unit, and a thermostated column oven. Chromatographic separation was achieved on an Intrada Amino Acid column (100 mm × 3 mm, 3 µm), which provides reproducible retention of both hydrophilic and hydrophobic amino acids.

The mobile phase consisted of Solvent A: acetonitrile/tetrahydrofuran/25 mM ammonium formate/formic acid (9/75/16/0.3, v/v), and Solvent B: acetonitrile/100 mM ammonium formate (20/80, v/v). A gradient elution program was applied at a flow rate of 0.6 mL/min as follows: 0% B from 0–3.0 min, 0–17% B from 3.0–9.0 min, 17–100% B from 9.0–16.0 min, 100% B from 16.0–22.0 min, followed by re-equilibration at 0% B. The column oven temperature was maintained at 35°C, and the total run time was 22 minutes.

Mass spectrometric detection was performed in multiple reaction monitoring mode using positive electrospray ionization. The optimized ionization parameters were as follows: capillary voltage, 4.0 kV; interface temperature, 300°C; desolvation line temperature, 300°C; block temperature, 400°C; nebulizing gas, 1.5 L/min; drying gas, 15.0 L/min; and heating gas, 10 L/min. Collision-induced dissociation was performed using argon at 270 kPa. Raw data were processed using LabSolutions software, and processed outputs were exported for statistical analysis.

### Method validation

The LC–MS/MS method was validated to confirm its suitability for quantitative determination of salivary free amino acids. Validation parameters included linearity, sensitivity, accuracy, and precision. Linearity was evaluated using six-point calibration curves prepared across the working range of 2–100 µM. Sensitivity was assessed using the limit of detection and limit of quantification based on signal-to-noise ratios of approximately 3:1 and 10:1, respectively. Accuracy was assessed using recovery experiments at multiple concentration levels, and precision was assessed using replicate analyses to determine intra-day and inter-day relative standard deviation. These validation procedures were performed to ensure reliable quantification of proline, valine, phenylalanine, isoleucine, leucine, and lysine in saliva.

### SFAA profile index

A composite SFAA profile index was calculated to summarize the combined salivary amino acid signal. The index was derived using the amino acids that demonstrated stronger discriminatory performance in the primary analysis: phenylalanine, leucine, isoleucine, valine, and proline. The index was calculated as the sum of these five amino acid concentrations:

SFAA profile index = phenylalanine + leucine + isoleucine + valine + proline

Lysine was not included in the composite index because it demonstrated weaker discriminatory performance compared with the other amino acids. The SFAA profile index was used for ROC analysis and reduced multivariable logistic regression to minimize model overfitting. Component selection and assessment of the index used the same participants.

### Statistical analysis

Statistical analysis was performed using SPSS version 26, GraphPad Prism version 8.0.2, and R version 4.3. Categorical variables were summarized as frequencies and percentages. Continuous variables were summarized as mean ± standard deviation and median with interquartile range where appropriate. Group comparisons for continuous variables were performed using the independent-samples t-test for normally distributed variables and the Mann–Whitney U test for non-normally distributed variables. Comparisons involving more than two groups were performed using the Kruskal–Wallis test. Categorical variables were compared using the Chi-square test or Fisher’s exact test when expected cell counts were small. The full-cohort reanalysis used Python with NumPy and SciPy.

Primary analyses used the laboratory workbook concentrations for all 63 specimens. Laboratory profiles were linked to clinical records within case or control status by agreement across the available amino acid measurements at the precision of the master sheet. Each record had a unique within-group match. Numeric zeros were retained as recorded, without assigning a biological interpretation. The clinical master sheet marked isoleucine as missing for one case and proline for one control. A sensitivity analysis of the five-component index excluded those two participants (33 cases and 28 controls). No missing value was imputed.

We calculated empirical ROC AUCs and DeLong 95% confidence intervals. The index and valine were compared using a two-sided paired DeLong test. We selected the observed threshold maximizing the Youden index, classifying values at or above the threshold as positive. For internal assessment of the index AUC, we drew 2,000 stratified bootstrap samples with replacement, retaining the original case and control counts. In each sample we ranked the six amino acids by AUC, summed the five highest-ranked concentrations and evaluated that index in both the bootstrap sample and the original cohort. We subtracted the mean difference between those AUCs from the apparent index AUC. No independent validation cohort was available.

Logistic regression analyses were performed with OSCC case status coded as 1 and healthy control status coded as 0. Univariate logistic regression was used to explore factors associated with OSCC status. Amino acid odds ratios were reported per 10 µmol/L increase to improve interpretability. To reduce overfitting, the adjusted model used a reduced set of clinically relevant predictors and the composite SFAA profile index rather than entering all individual amino acids simultaneously. Adjusted estimates were interpreted as exploratory because of the modest sample size and wide confidence intervals. A p-value <0.05 was considered statistically significant.

### Use of artificial intelligence tools

OpenAI ChatGPT (Codex) assisted with manuscript revision and the preparation of Python scripts for cohort reconciliation, statistical reanalysis and plotting. Scripts were run on the supplied workbooks. Checks included within-group record matching, comparison of empirical areas under the curve with rank-based calculations and repetition of analyses in participants with complete master-sheet index components. Figs 4 and 5 were plotted from the recorded concentrations.

## Results

A total of 110 potential participants were initially approached for eligibility assessment. Due to COVID-19 related restrictions, difficulty in arranging hospital visits, and limited LC-MS/MS laboratory capacity at BRiCM, 47 individuals could not be enrolled. Consequently, 63 participants met the eligibility criteria and provided usable saliva samples, including 34 histopathologically confirmed OSCC cases and 29 healthy controls. No participants were lost after enrollment, and all 63 saliva specimens underwent LC–MS/MS analysis. Participant recruitment is summarized in Fig 2.

**Fig 2.**
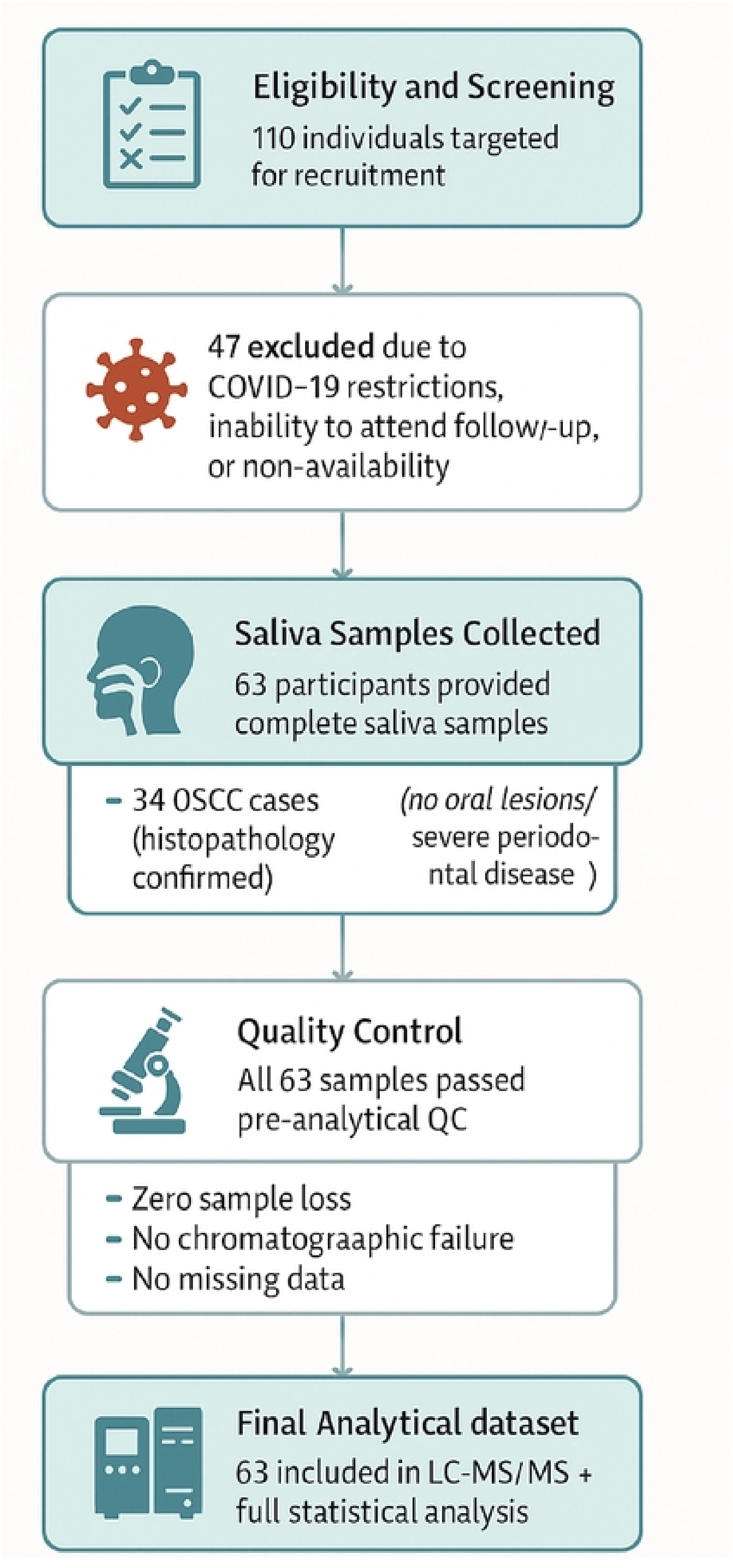
Recruitment and inclusion of participants.

### Participant characteristics

Of the 63 participants, 23/34 cases (67.6%) and 17/29 controls (58.6%) were aged 51–70 years. Women comprised 21/34 cases (61.8%) and 18/29 controls (62.1%). Betel quid chewing alone was reported by 22/34 cases (64.7%) and 11/29 controls (37.9%). Poor oral hygiene was recorded in 23/34 cases (67.6%) and 7/29 controls (24.1%) (Table 1).

**Table 1.** Baseline sociodemographic, comorbidity, oral hygiene, and oral habit characteristics of study participants (n = 63)

| **Variable** | **OSCC cases, n = 34** | **Healthy controls, n = 29** | **p-value** |
|---|---|---|---|
| Age group |  |  | 0.510 |
| 18–30 years | 0 (0.0) | 1 (3.4) |  |
| 31–50 years | 11 (32.4) | 11 (37.9) |  |
| 51–70 years | 23 (67.6) | 17 (58.6) |  |
| Sex |  |  | 0.980 |
| Male | 13 (38.2) | 11 (37.9) |  |
| Female | 21 (61.8) | 18 (62.1) |  |
| Socioeconomic status |  |  | 0.349 |
| Poor | 11 (32.4) | 5 (17.2) |  |
| Middle class | 14 (41.2) | 13 (44.8) |  |
| Rich | 9 (26.5) | 11 (37.9) |  |
| Educational level |  |  | 0.009 |
| Below SSC | 24 (70.6) | 11 (37.9) |  |
| SSC and above | 10 (29.4) | 18 (62.1) |  |
| Comorbidity status |  |  | 0.321 |
| Present | 10 (29.4) | 12 (41.4) |  |
| Absent | 24 (70.6) | 17 (58.6) |  |
| Oral habit status |  |  | 0.006 |
| No habit | 2 (5.9) | 10 (34.5) |  |
| Betel quid chewing | 22 (64.7) | 11 (37.9) |  |
| Smoking only | 2 (5.9) | 5 (17.2) |  |
| Both chewing and smoking | 8 (23.5) | 3 (10.3) |  |
| Poor oral hygiene, n (%) | 23 (67.6) | 7 (24.1) | <0.001 |

### Clinicopathological characteristics of OSCC cases

The clinicopathological characteristics of the 34 histopathologically confirmed OSCC cases are presented in Table 2. The most frequent tumor location was the vestibule, followed by the retromolar trigone and buccal mucosa. Most lesions showed an exophytic growth pattern. Regarding tumor burden, T2 lesions were the most common, followed by T4 lesions. Nodal involvement was frequently observed, and most cases were diagnosed at advanced clinical stages, with Stage III and Stage IV comprising the majority of OSCC cases.

**Table 2.** Clinicopathological characteristics of OSCC cases, n = 34.

| **Variable** | **Category** | **n (%)** |
|---|---|---|
| Tumor location | Vestibule | 15 (44.1) |
|  | Retromolar trigone | 9 (26.5) |
|  | Buccal mucosa | 7 (20.6) |
|  | Tongue | 2 (5.9) |
|  | Palatal mucosa | 1 (2.9) |
| Type of growth | Exophytic | 27 (79.4) |
|  | Endophytic | 7 (20.6) |
| Tumor size category | T1 | 4 (11.8) |
|  | T2 | 19 (55.9) |
|  | T3 | 3 (8.8) |
|  | T4 | 8 (23.5) |
| Nodal status | N0 | 2 (5.9) |
|  | N1 | 16 (47.1) |
|  | N2 | 8 (23.5) |
|  | N3 | 8 (23.5) |
| Clinical stage | Stage II | 2 (5.9) |
|  | Stage III | 15 (44.1) |
|  | Stage IV | 17 (50.0) |

### Distribution of OSCC

The vestibule was the most frequent tumor site (15/34, 44.1%). Exophytic lesions accounted for 27/34 cases (79.4%), and 17/34 cases (50.0%) were stage IV (Fig 3).

**Fig 3.**
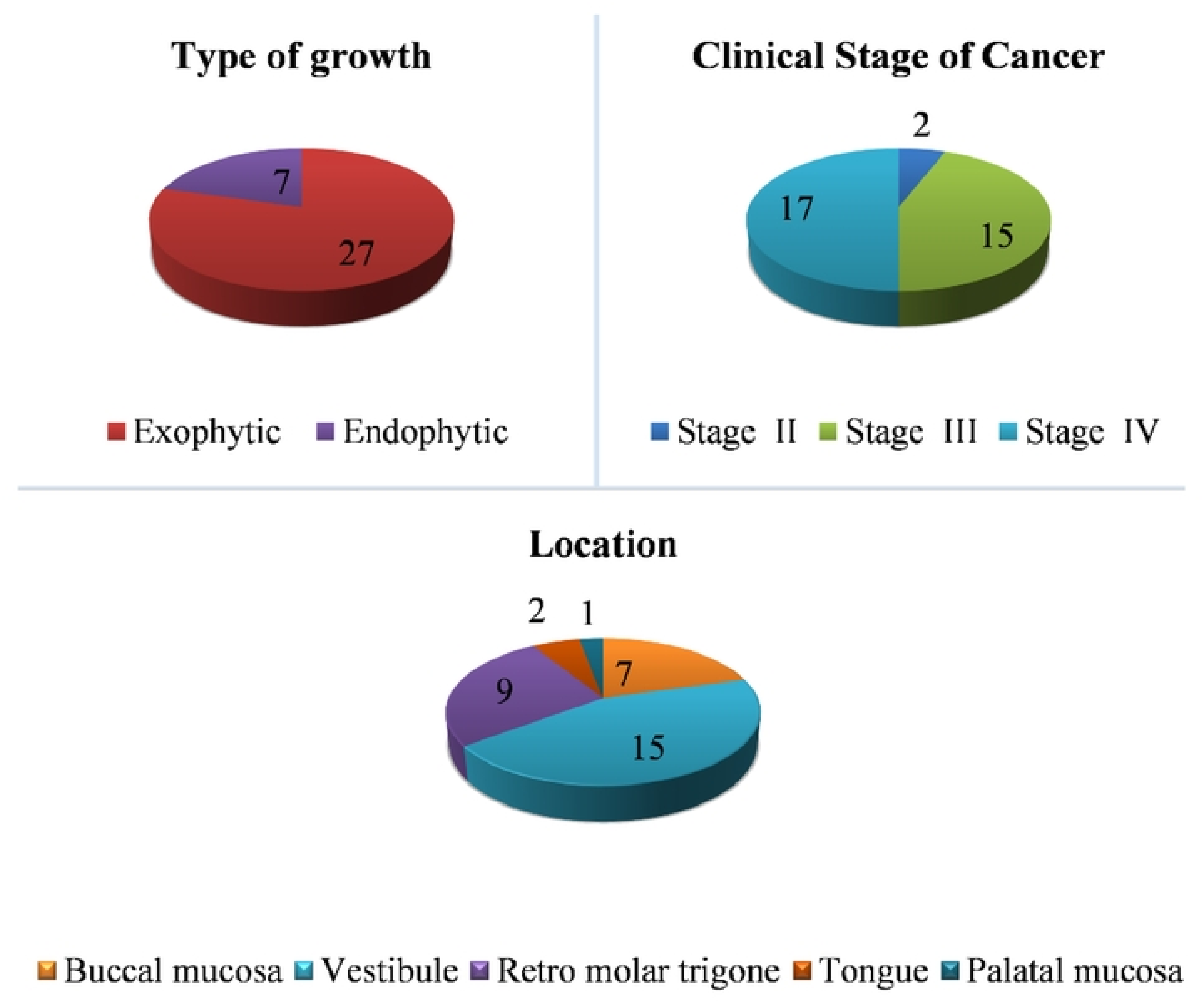
Clinicopathological distribution of the 34 cases.

### Salivary Free Amino Acid Concentrations in OSCC and Controls

Proline, valine, phenylalanine, isoleucine and leucine concentrations were higher in OSCC cases than in controls (all p < 0.01). Lysine showed no significant group difference (p = 0.624). Table 3 summarizes concentrations for all 63 participants.

**Table 3.**
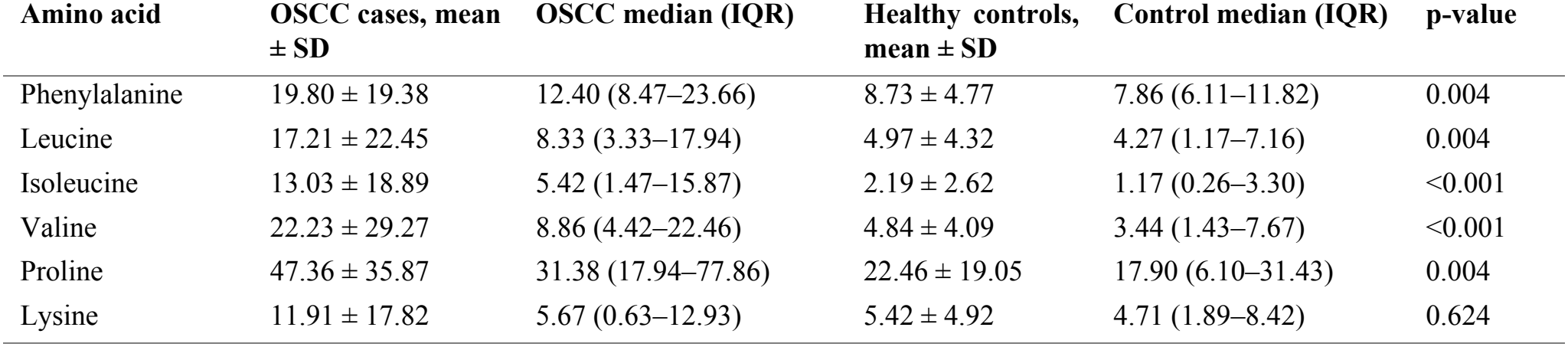
Comparison of salivary free amino acid concentrations between OSCC cases and healthy controls (34 cases and 29 controls)

| **Amino acid** | **OSCC cases, mean ± SD** | **OSCC median (IQR)** | **Healthy controls, mean ± SD** | **Control median (IQR)** | **p-value** |
|---|---|---|---|---|---|
| Phenylalanine | 19.80 ± 19.38 | 12.40 (8.47–23.66) | 8.73 ± 4.77 | 7.86 (6.11–11.82) | 0.004 |
| Leucine | 17.21 ± 22.45 | 8.33 (3.33–17.94) | 4.97 ± 4.32 | 4.27 (1.17–7.16) | 0.004 |
| Isoleucine | 13.03 ± 18.89 | 5.42 (1.47–15.87) | 2.19 ± 2.62 | 1.17 (0.26–3.30) | <0.001 |
| Valine | 22.23 ± 29.27 | 8.86 (4.42–22.46) | 4.84 ± 4.09 | 3.44 (1.43–7.67) | <0.001 |
| Proline | 47.36 ± 35.87 | 31.38 (17.94–77.86) | 22.46 ± 19.05 | 17.90 (6.10–31.43) | 0.004 |
| Lysine | 11.91 ± 17.82 | 5.67 (0.63–12.93) | 5.42 ± 4.92 | 4.71 (1.89–8.42) | 0.624 |

Fig 4 compares controls with Stage III and Stage IV cases. The two Stage II cases were excluded from this figure because of the small subgroup size. Overall group differences were observed for phenylalanine, leucine, isoleucine, valine, proline.

**Fig 4.**
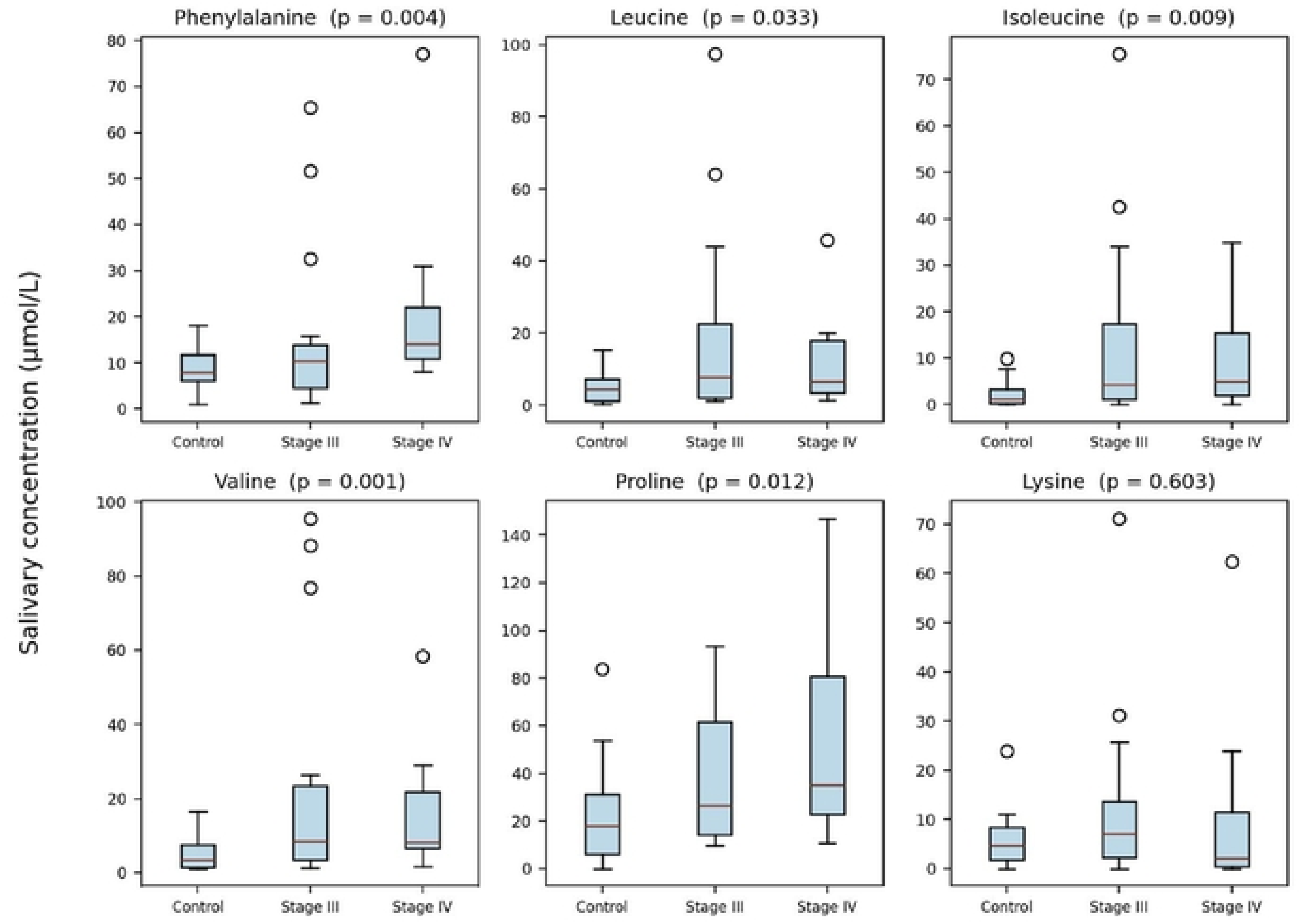
Salivary amino acid concentrations in controls (n = 29), stage III cases (n = 15) and stage IV cases (n = 17). P-values are from exploratory Kruskal–Wallis tests.

Fig 5 includes all 63 participants. Overall group differences were observed for phenylalanine, leucine, isoleucine, valine, proline.

**Fig 5.**
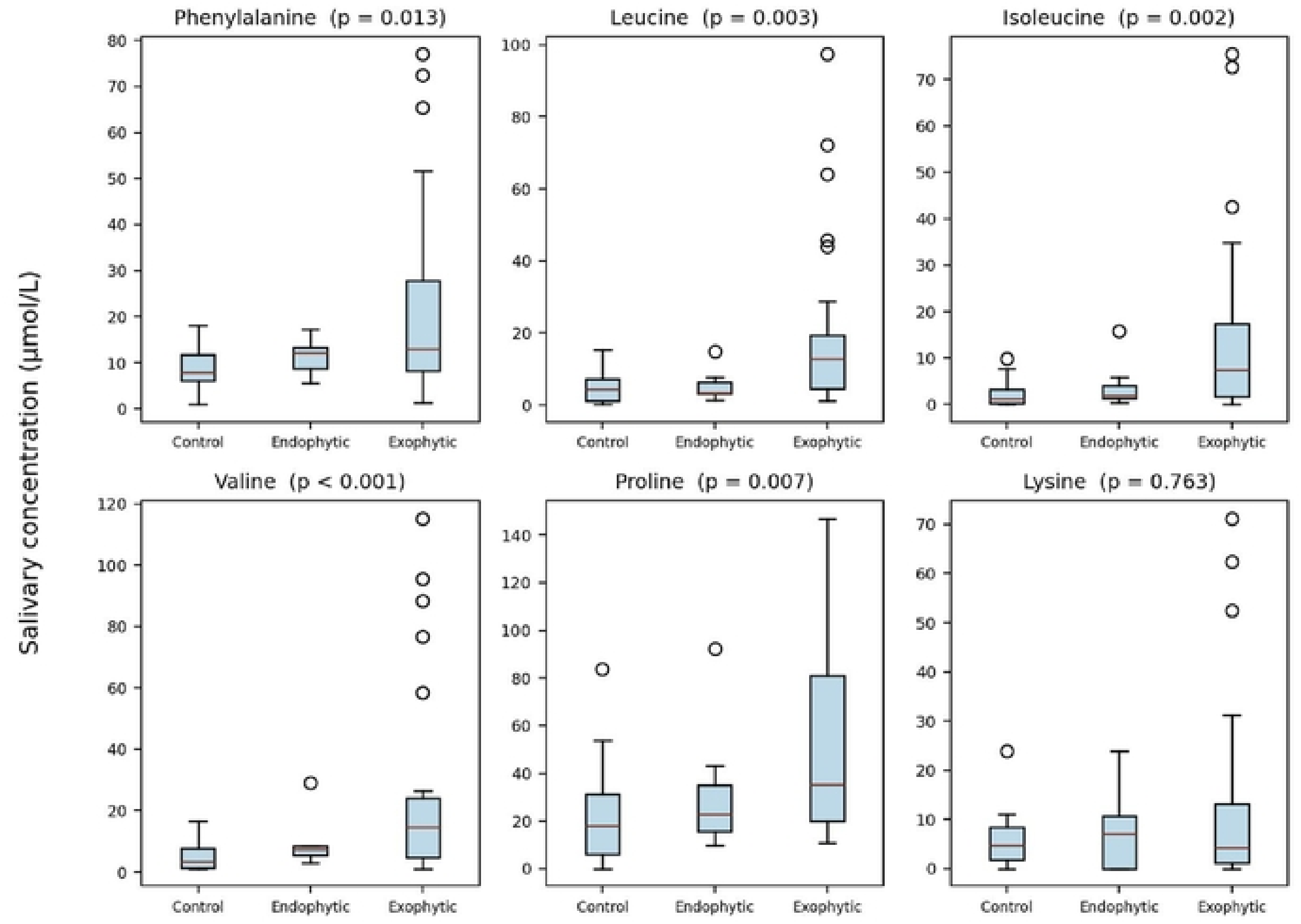
Salivary amino acid concentrations in controls (n = 29) and cases with endophytic (n = 7) or exophytic (n = 27) lesions. P-values are from exploratory Kruskal–Wallis tests.

### Exploratory relationship between SFAA profile index and clinicopathological features

All 34 OSCC cases had clinical data and a five-component index in the laboratory workbook. One Stage III case with an exophytic T1, N1 lesion had isoleucine recorded as missing in the clinical master sheet but as zero in the laboratory workbook. The earlier master-sheet analysis therefore included 33 cases. Table 4 uses the laboratory-recorded concentrations for all 34. The exploratory subgroup comparisons did not reach statistical significance.

**Table 4.** Composite SFAA profile index by clinicopathological characteristic among all OSCC cases (n = 34)

| **Variable** | **Category** | **n** | **SFAA profile index, median (IQR)** | **p-value** |
|---|---|---|---|---|
| Clinical stage | Stage II | 2 | 265.21 (181.25–349.16) | 0.332 |
|  | Stage III | 15 | 73.48 (41.11–114.29) |  |
|  | Stage IV | 17 | 105.28 (50.41–114.47) |  |
| Stage group | Stage II/III | 17 | 75.30 (44.26–146.00) | 0.890 |
|  | Stage IV | 17 | 105.28 (50.41–114.47) |  |
| Type of growth | Exophytic | 27 | 82.58 (58.83–162.77) | 0.163 |
|  | Endophytic | 7 | 50.41 (43.85–82.34) |  |
| Tumor size | T1 | 4 | 62.85 (43.93–162.24) | 0.722 |
|  | T2 | 19 | 76.56 (48.69–112.46) |  |
|  | T3 | 3 | 71.51 (47.68–89.41) |  |
|  | T4 | 8 | 120.97 (49.08–191.77) |  |
| Nodal status | N0 | 2 | 265.21 (181.25–349.16) | 0.319 |
|  | N1 | 16 | 74.39 (42.69–175.25) |  |
|  | N2 | 8 | 51.66 (41.97–108.42) |  |
|  | N3 | 8 | 107.87 (66.80–130.73) |  |

### Diagnostic performance of salivary free amino acids and SFAA profile index

In the primary analysis (34 cases and 29 controls), the apparent AUC was 0.796 for the index and 0.783 for valine. The paired difference calculated before rounding was 0.012 (95% CI −0.080 to 0.105, p = 0.797). The mean bootstrap optimism was 0.001, giving a corrected index AUC of 0.795. At the Youden threshold of 97.295 µmol/L, the index identified 15 of 34 cases (44.1% sensitivity) and classified all 29 controls as negative (100.0% specificity). Restriction to participants with all five components documented in the master sheet (33 cases and 28 controls) gave AUCs of 0.786 for the index and 0.810 for valine (difference −0.024, 95% CI −0.104 to 0.056, p = 0.561). Fig 6 shows the ROC curves, and Table 5 gives the corresponding estimates.

**Fig 6.**
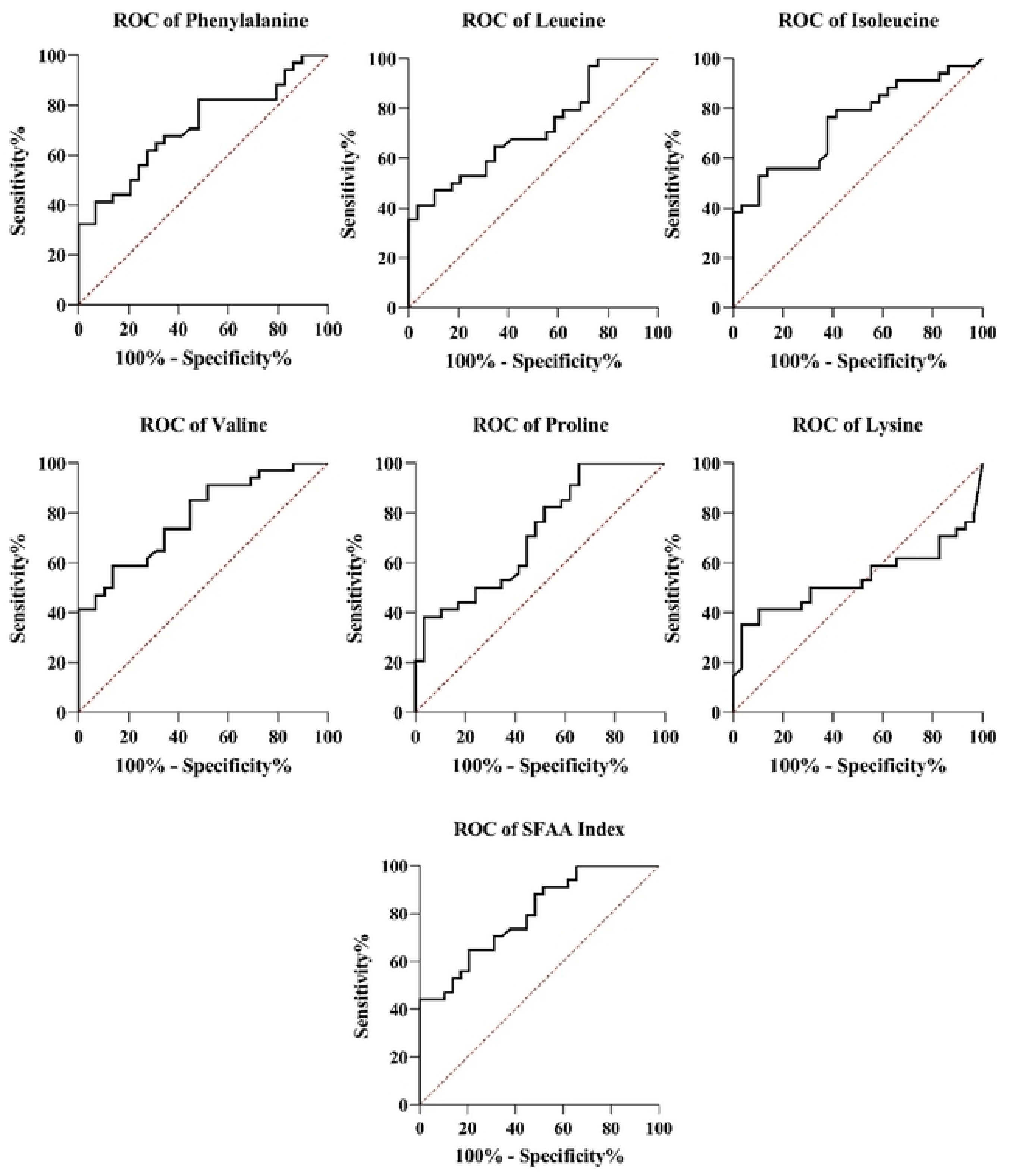
Receiver operating characteristic curves for individual amino acids and the composite index.

**Table 5.**
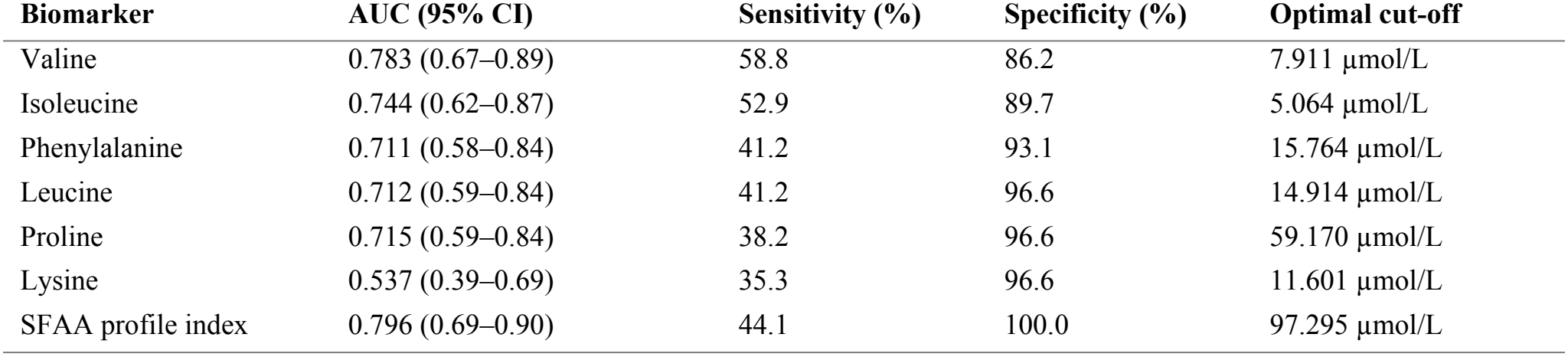
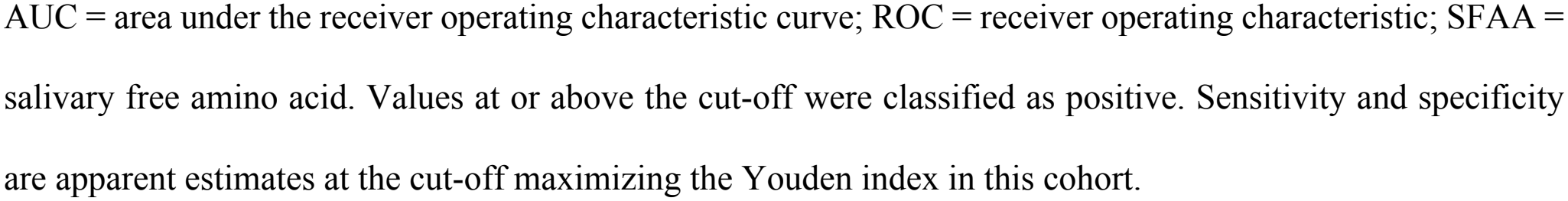
Diagnostic performance of individual salivary free amino acids and the composite SFAA profile index for distinguishing OSCC cases from healthy controls (N = 63)

| **Biomarker** | **AUC (95% CI)** | **Sensitivity (%)** | **Specificity (%)** | **Optimal cut-off** |
|---|---|---|---|---|
| Valine | 0.783 (0.67–0.89) | 58.8 | 86.2 | 7.911 µmol/L |
| Isoleucine | 0.744 (0.62–0.87) | 52.9 | 89.7 | 5.064 µmol/L |
| Phenylalanine | 0.711 (0.58–0.84) | 41.2 | 93.1 | 15.764 µmol/L |
| Leucine | 0.712 (0.59–0.84) | 41.2 | 96.6 | 14.914 µmol/L |
| Proline | 0.715 (0.59–0.84) | 38.2 | 96.6 | 59.170 µmol/L |
| Lysine | 0.537 (0.39–0.69) | 35.3 | 96.6 | 11.601 µmol/L |
| SFAA profile index | 0.796 (0.69–0.90) | 44.1 | 100.0 | 97.295 µmol/L |

AUC = area under the receiver operating characteristic curve; ROC = receiver operating characteristic; SFAA = salivary free amino acid. Values at or above the cut-off were classified as positive. Sensitivity and specificity are apparent estimates at the cut-off maximizing the Youden index in this cohort.

### Logistic regression analysis of factors associated with OSCC

The univariate and adjusted models included all 63 participants. Table 6 summarizes the univariate estimates. In the adjusted model, higher SFAA index values were associated with higher odds of OSCC after adjustment for oral habits, oral hygiene and comorbidity. Estimates for oral habits and oral hygiene were imprecise.

**Table 6.**
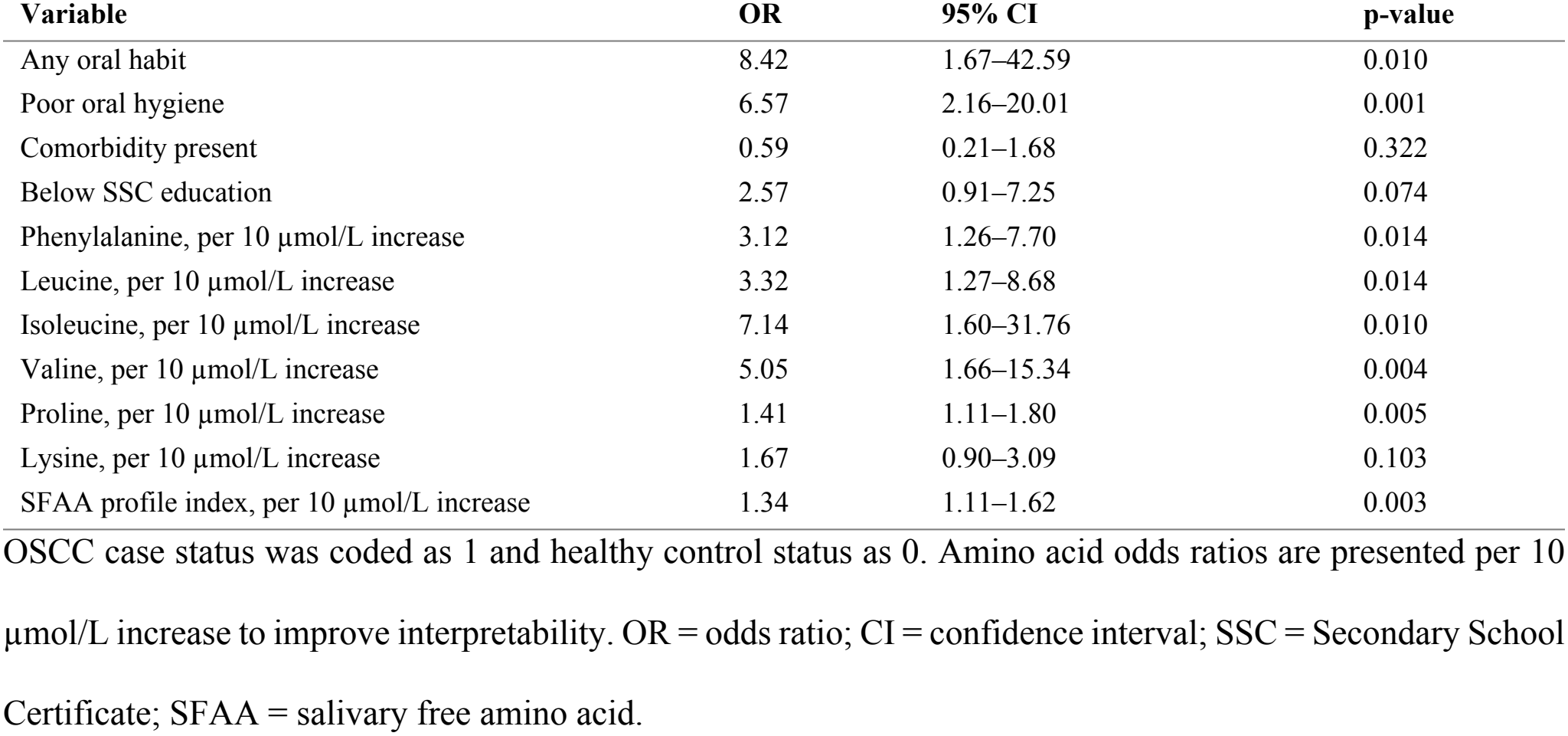
Univariate logistic regression analysis of factors associated with OSCC status (N = 63)

| **Variable** | **OR** | **95% CI** | **p-value** |
|---|---|---|---|
| Any oral habit | 8.42 | 1.67–42.59 | 0.010 |
| Poor oral hygiene | 6.57 | 2.16–20.01 | 0.001 |
| Comorbidity present | 0.59 | 0.21–1.68 | 0.322 |
| Below SSC education | 2.57 | 0.91–7.25 | 0.074 |
| Phenylalanine, per 10 µmol/L increase | 3.12 | 1.26–7.70 | 0.014 |
| Leucine, per 10 µmol/L increase | 3.32 | 1.27–8.68 | 0.014 |
| Isoleucine, per 10 µmol/L increase | 7.14 | 1.60–31.76 | 0.010 |
| Valine, per 10 µmol/L increase | 5.05 | 1.66–15.34 | 0.004 |
| Proline, per 10 µmol/L increase | 1.41 | 1.11–1.80 | 0.005 |
| Lysine, per 10 µmol/L increase | 1.67 | 0.90–3.09 | 0.103 |
| SFAA profile index, per 10 µmol/L increase | 1.34 | 1.11–1.62 | 0.003 |

OSCC case status was coded as 1 and healthy control status as 0. Amino acid odds ratios are presented per 10 µmol/L increase to improve interpretability. OR = odds ratio; CI = confidence interval; SSC = Secondary School Certificate; SFAA = salivary free amino acid.

The reduced multivariable model was used to minimize overfitting and improve model stability in view of the modest sample size. Instead of entering all six amino acids simultaneously, the composite SFAA profile index was included as a single biomarker variable. This approach allowed adjustment for key clinical covariates while reducing the number of predictors in the model. Adjusted estimates are shown in Table 7.

**Table 7.**
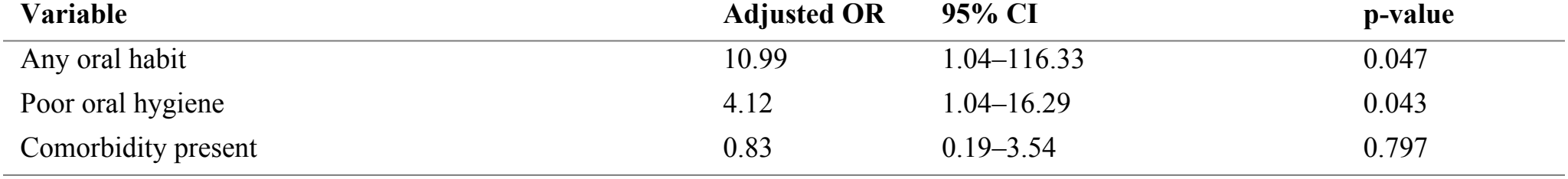
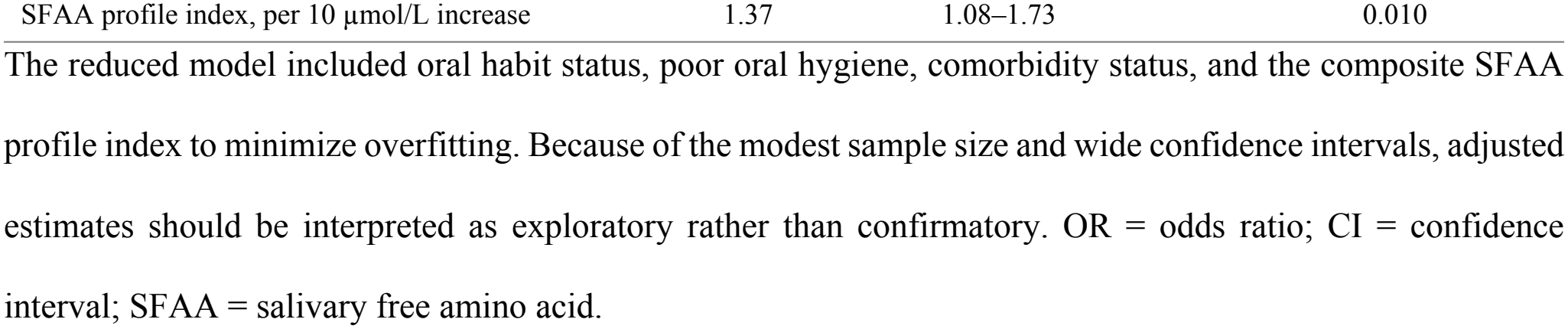
Reduced exploratory multivariable logistic regression model for OSCC status (N = 63)

### Analytical performance and determination of salivary free amino acids by LC–MS/MS

Efficient separation and reliable quantification of salivary free amino acids are essential for biomarker analysis. In the present study, the chromatographic conditions and gradient elution program were optimized to achieve satisfactory separation of the six target amino acids within a total run time of 22 minutes. Multiple reaction monitoring was used for analyte detection, and the optimized retention times, precursor ions, product ions, collision energies, and dwell times are summarized in Table 8. The method showed consistent chromatographic performance and was suitable for quantification of the selected salivary amino acids.

**Table 8.** Multiple reaction monitoring transitions and optimized LC–MS/MS parameters for quantification of salivary free amino acids.

| **Amino acid** | **Retention time (min)** | **Precursor ion (m/z)** | **Product ion (m/z)** | **Collision energy (V)** | **Dwell time (ms)** |
|---|---|---|---|---|---|
| Phenylalanine | 3.541 | 166.10 | 120.10 | −15.0 | 50.0 |
| Leucine | 4.394 | 132.10 | 86.30 | −11.0 | 50.0 |
| Isoleucine | 4.542 | 132.10 | 86.30 | −11.0 | 50.0 |
| Valine | 5.628 | 118.20 | 72.00 | −12.0 | 50.0 |
| Proline | 6.944 | 116.10 | 70.10 | −16.0 | 50.0 |
| Lysine | 16.670 | 147.00 | 84.10 | −17.0 | 50.0 |

LC–MS/MS = liquid chromatography–tandem mass spectrometry; MRM = multiple reaction monitoring; m/z = mass-to-charge ratio. Phenylalanine, leucine, isoleucine, valine, proline, and lysine were quantified using optimized MRM transitions.

**Table 9.** Analytical performance characteristics of the LC–MS/MS method for salivary free amino acid quantification.

| **Amino acid** | **S/N ratio** | **Calibration curve** | **Linearity (R<sup>2</sup>)** | **Calibration range (µM)** | **LOD (µM)** | **LOQ (µM)** | **Intra-day precision, RSD %** | **Inter-day precision, RSD %** | **Recovery, mean %** |
|---|---|---|---|---|---|---|---|---|---|
| Phenylalanine | 27.2 | y = 25989.38x − 21621.72 | 0.9999 | 2–100 | 0.24 | 1.98 | 0.27 | 3.84 | 101.9 |
| Leucine | 8.1 | y = 9497.501x − 413.9832 | 0.9997 | 2–100 | 0.68 | 1.65 | 0.18 | 0.03 | 90.7 |
| Isoleucine | 10.7 | y = 9279.141x + 8784.554 | 0.9993 | 2–100 | 0.61 | 1.85 | 0.03 | 2.71 | 100.3 |
| Valine | 10.5 | y = 12145.58x − 1748.107 | 0.9988 | 2–100 | 0.62 | 2.01 | 0.74 | 4.34 | 99.2 |
| Proline | 14.9 | y = 24028.64x − 26385.82 | 0.9982 | 2–100 | 0.43 | 1.92 | 1.05 | 2.05 | 91.6 |
| Lysine | 104.9 | y = 21696.42x + 16324.84 | 1.0000 | 2–100 | 0.07 | 1.97 | 0.45 | 8.21 | 100.5 |

S/N = signal-to-noise ratio; R<sup>2</sup> = coefficient of determination; LOD = limit of detection; LOQ = limit of quantification; RSD = relative standard deviation. Precision was assessed using replicate analyses, and recovery was calculated from spiked saliva samples. These validation findings support the suitability of the LC–MS/MS method for quantitative salivary free amino acid profiling.

The analytical performance of the LC–MS/MS method was evaluated to confirm its suitability for quantitative salivary amino acid analysis. All six amino acids demonstrated excellent linearity across the working calibration range, with correlation coefficients of at least 0.998. The method also showed acceptable sensitivity, accuracy, and precision, with recovery values ranging from 90.7% to 101.9%. Intra-day precision remained below 2%, and inter-day precision remained below 9%, supporting the reliability and reproducibility of the analytical method.

Representative MRM chromatograms are shown to demonstrate the chromatographic separation and detection performance of the optimized LC–MS/MS method. Fig 7 presents chromatograms obtained from a blank matrix, a 100 μM mixed amino acid standard, and an OSCC case saliva sample, showing clear detection of the target amino acids with satisfactory peak resolution. Fig 8 presents the chromatographic profile of a healthy control saliva sample analyzed under the same optimized conditions. Together, these chromatograms support the selectivity and reproducibility of the method used for salivary free amino acid quantification.

**Fig 7.**
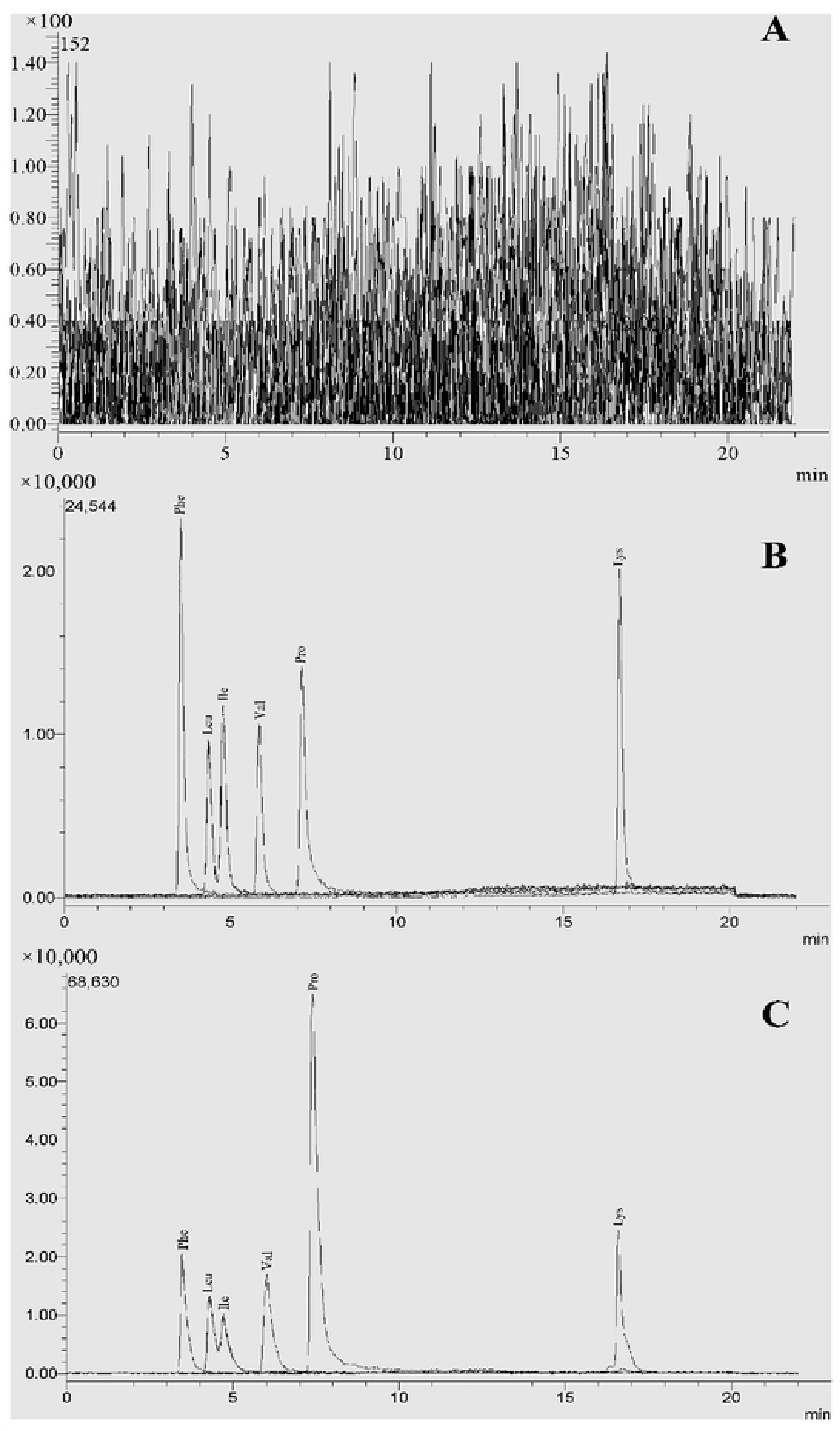
Multiple reaction monitoring chromatograms for a blank matrix (A), a 100 µM mixed standard (B) and a case saliva sample (C).

**Fig 8.**
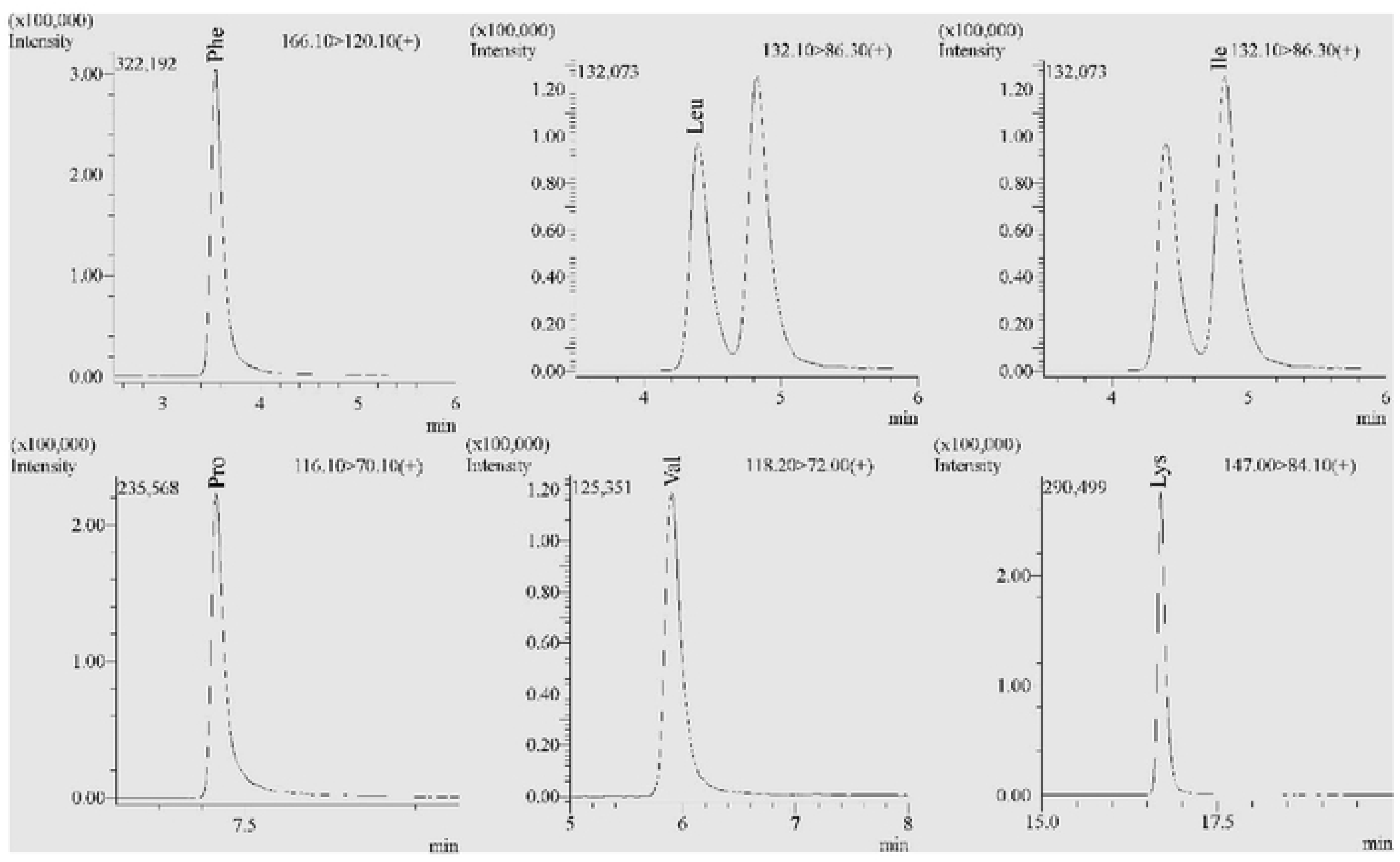
Multiple reaction monitoring chromatograms for a healthy control saliva sample.

## Discussion

Oral squamous cell carcinoma (OSCC) remains a major public health concern in South and South-East Asia, where tobacco use, betel quid chewing, poor oral hygiene, and delayed healthcare-seeking continue to contribute to late clinical presentation and poor outcomes [1–7]. Although histopathological examination remains the diagnostic gold standard, it is invasive and may not be feasible as a first-line screening approach in all settings [8,9]. Therefore, saliva-based biomarkers are increasingly being investigated as non-invasive adjunctive tools for OSCC risk assessment and clinical triage [10–13]. In the present case–control study, salivary free amino acid profiling was performed using a validated UPLC–MS/MS method among histopathologically confirmed OSCC cases and healthy controls from Bangladesh. The principal finding was that salivary concentrations of phenylalanine, leucine, isoleucine, valine, and proline were higher among OSCC cases than controls. The five-amino-acid index showed moderate discrimination in the cohort used to derive it.

The novelty of this study lies in its Bangladesh-specific evaluation of salivary free amino acid alterations in OSCC using a targeted UPLC–MS/MS platform. Previous studies from other populations have reported altered salivary amino acid and metabolomic profiles in oral cancer; however, Bangladesh-specific evidence remains limited despite the high regional burden of betel quid- and tobacco-associated OSCC [12,13,18–21]. This study therefore provides population-specific preliminary evidence and evaluates both individual amino acids and a composite salivary amino acid profile index in a clinical context where non-invasive and scalable diagnostic adjuncts may have practical value.

Proline, valine, phenylalanine, isoleucine and leucine concentrations were higher in OSCC cases than in controls (all p < 0.01). Lysine showed no significant group difference (p = 0.624). These findings are broadly consistent with previous salivary metabolomic studies in oral cancer. Sugimoto et al. reported altered salivary metabolomic profiles in oral cancer, including amino acid-related metabolites [18]. Ohshima et al. also observed altered salivary metabolic profiles among Japanese patients with OSCC [19]. Lohavanichbutr et al. demonstrated that salivary metabolite profiling could distinguish patients with oral cavity squamous cell carcinoma from normal controls [20]. Similarly, Reddy et al. reported altered salivary amino acid profiles among OSCC patients using high-performance liquid chromatography [21]. Differences across studies may reflect variation in ethnicity, dietary exposure, tumor site distribution, oral habits, periodontal status, sample processing, analytical platforms, and clinical stage composition [12,13].

The elevation of branched-chain amino acids, particularly leucine, isoleucine, and valine, is biologically plausible in the context of cancer-associated metabolic reprogramming. Tumor cells require amino acids not only for protein synthesis but also for energy production, redox balance, nucleotide biosynthesis, and regulation of intracellular signaling pathways [14,15]. Leucine is especially relevant because it can activate mechanistic target of rapamycin complex 1 signaling, which promotes protein synthesis, cell growth, and anabolic metabolism [16,26]. Increased availability of branched-chain amino acids may therefore support tumor proliferation and biosynthetic demand. In OSCC, where tumors develop within a metabolically active oral microenvironment, elevated salivary branched-chain amino acids may reflect a combined signal from tumor tissue turnover, local inflammation, altered epithelial metabolism, and systemic metabolic adaptation.

Phenylalanine and proline elevations may also have biological relevance. Phenylalanine may reflect altered aromatic amino acid metabolism and increased protein turnover, while proline is closely linked with collagen remodeling, extracellular matrix turnover, oxidative stress response, and tumor–stromal interaction [14,15,17]. OSCC invasion requires continuous remodeling of the extracellular matrix, and proline-rich collagen metabolism may contribute to the salivary amino acid signature observed in cancer patients. Lysine showed little discrimination between cases and controls.

The tumor microenvironment provides an important framework for interpreting these salivary amino acid alterations. OSCC develops within a complex biological niche composed of malignant epithelial cells, inflammatory cells, stromal fibroblasts, extracellular matrix, oral microbiota, and saliva-borne host factors [27]. These components can influence amino acid release, proteolysis, oxidative stress, immune signaling, and local metabolic exchange. Poor oral hygiene and periodontal inflammation may further modify the salivary metabolome by increasing inflammatory exudate, bacterial metabolic products, gingival bleeding, and tissue breakdown. This is particularly important because poor oral hygiene was more frequent among OSCC cases and remained associated with OSCC status in the reduced multivariable model. Therefore, salivary amino acid changes in OSCC should not be viewed as tumor-cell-specific signals alone; rather, they may represent an integrated metabolic signature of tumor biology, oral inflammation, and host–microenvironment interaction.

Emerging evidence also supports a connection between amino acid metabolism, glycolytic reprogramming, lactate metabolism, and epigenetic regulation in cancer. In highly glycolytic tumors, lactate is increasingly recognized not only as a metabolic by-product but also as a regulator of immune suppression, tumor progression, and epigenetic modification through protein lactylation [28]. Protein lactylation, particularly lysine lactylation, may influence gene expression, macrophage polarization, and tumor immune escape. Although lactate and lactylation were not measured in the present study, these pathways are relevant to OSCC biology because amino acid utilization, glycolysis, inflammatory signaling, and epigenetic remodeling are interconnected features of tumor metabolic adaptation. Future OSCC salivary metabolomic studies should therefore consider integrating amino acid profiling with lactate-related metabolites and protein lactylation markers to better characterize metabolic–epigenetic phenotypes in oral cancer.

The baseline clinical characteristics observed in this study are consistent with the epidemiological profile of OSCC in high-risk South Asian populations. Most OSCC cases were older adults, supporting the role of cumulative carcinogen exposure and long latency in oral carcinogenesis [1–4]. Educational status was lower among cases than controls, which may reflect differences in health literacy, risk awareness, oral hygiene practices, access to preventive dental care, and timely clinical consultation. Oral habits differed significantly between groups, with betel quid chewing being the most common habit among OSCC cases. This finding aligns with extensive evidence identifying betel quid and tobacco exposure as major contributors to OSCC in South and South-East Asia [2–4]. However, because the study was not designed as a causal risk-factor study and the sample size was modest, these findings should be interpreted as supportive contextual evidence rather than definitive etiological estimates.

Clinicopathological assessment showed that the vestibule was the most frequent tumor location, followed by the retromolar trigone and buccal mucosa. Site distribution may vary across populations depending on chewing practices, placement of betel quid, tobacco exposure pattern, local mucosal irritation, and referral pathways [1–4]. Most lesions were exophytic, and most cases were Stage III or Stage IV, indicating advanced clinical presentation. This stage distribution is important for interpretation: although salivary amino acid profiling showed discriminatory potential, the present findings should not be overinterpreted as evidence for early OSCC diagnosis. Rather, the results support the hypothesis that OSCC is associated with a detectable salivary amino acid signature, which requires validation in cohorts enriched with early-stage OSCC and oral potentially malignant disorders.

Exploratory subgroup analysis of the composite SFAA profile index across clinical stage, growth pattern, tumor size category, and nodal status showed variation in median values but no statistically significant differences. This suggests that the composite amino acid signal may distinguish OSCC cases from controls more clearly than it differentiates tumor burden subgroups within the OSCC cohort. However, the subgroup analyses were limited by small cell counts, especially for Stage II disease and some tumor-size and nodal-status categories. Therefore, the absence of statistically significant subgroup differences should not be interpreted as evidence that lesion size or stage has no biological influence on salivary amino acid concentrations. Larger studies with balanced representation across tumor stage, lesion size, lesion multiplicity, and nodal status are needed to clarify whether salivary amino acid levels reflect tumor burden.

The index and valine showed similar discrimination. The paired confidence interval was compatible with either a decrease or an increase in AUC from combining five markers. Excluding the two participants with discordant zero and missing entries gave the same interpretation. Bootstrap correction for component selection produced little change in the index AUC in this cohort. The cut-off was selected in the same small sample, and its sensitivity and specificity require independent assessment.

The full-cohort adjusted odds ratio for the SFAA index was 1.37 per 10 µmol/L (95% CI 1.08–1.73). Restricting the model to participants with complete index components in the master sheet (33 cases and 28 controls) yielded a similar estimate (1.36, 95% CI 1.07–1.72). The wide interval for oral habits in the primary model (1.04–116.33) illustrates the imprecision of adjustment in this cohort. Residual confounding by periodontal or metabolic disease remains plausible.

The analytical performance of the LC–MS/MS method strengthens the technical credibility of the findings. The method achieved satisfactory chromatographic separation of all six target amino acids within a 22-minute run time and demonstrated strong linearity, sensitivity, precision, and recovery [22–24]. The use of multiple reaction monitoring allowed selective detection of the target amino acids in saliva, while representative chromatograms confirmed consistent analytical behavior across blank, standard, OSCC case, and healthy control samples. These validation results support the suitability of the method for targeted salivary amino acid quantification. However, analytical validity does not automatically establish clinical validity; therefore, future work should test this method in larger independent clinical cohorts.

### Limitations

This study has several limitations. The sample size was modest, and participants were recruited from hospital-based settings using convenience sampling, which may limit generalizability. Most OSCC cases were clinically advanced; therefore, the findings should not be interpreted as definitive evidence for early OSCC diagnosis. Although oral hygiene status and overall comorbidity were recorded, formal periodontal staging, subgingival scaling status, and diabetes-specific coding were not systematically available; therefore, residual confounding from periodontal inflammation and metabolic disorders cannot be excluded. Lesion multiplicity, symptom duration, and longitudinal follow-up data were also not consistently captured. In addition, the ROC model was developed and evaluated in the same dataset with bootstrap assessment of the index AUC only. The threshold and its operating characteristics remain exploratory, and external validation is needed. Finally, only six amino acids were quantified; larger multicentre prospective studies with early-stage OSCC, oral potentially malignant disorders, detailed periodontal and metabolic assessment, broader metabolomic profiling, and independent validation are required before clinical application. The workbooks did not specify how readings below the quantification limit were handled. One case and one control had identical six-analyte profiles and were retained under their distinct clinical identifiers. Confirmation against the instrument records is needed.

### Conclusions

In this case–control study, salivary concentrations of selected free amino acids, including valine, isoleucine, leucine, phenylalanine, and proline, were higher among OSCC cases than healthy controls. The five-amino-acid index showed moderate discrimination within this cohort, with an AUC close to that of valine alone. Given the differences in oral exposures, the predominance of Stage III–IV disease (32 of 34 cases) and the absence of external validation, these findings are hypothesis-generating. The utility of the index for early OSCC detection remains unestablished. Larger multicentre prospective studies including early-stage OSCC, oral potentially malignant disorders, detailed periodontal and metabolic assessment, broader metabolomic profiling, and independent validation are required before clinical application.

## Consent for publication

Not applicable.

## Data availability

The participant-level data are subject to institutional confidentiality restrictions. Researchers may request access from the corresponding author, Ahmed Ullah Shuvo.

## Competing interests

The authors declare that they have no competing interests.

## Author contributions

Conception and design: D.M., M.H.R., M.A., A.U.S.; Development of methodology: M.H.R., M.M.H., M.I., S.A.M., S.A., M.K., A.U.S.; Acquisition of data: D.M., S.P., M.S.I., M.A.F., K.A., A.U.S., S.A.M., S.A.; Analysis and interpretation of data: M.H.R., M.M.H., M.I., M.K., M.A.; Writing, review, and/or revision of the manuscript: D.M., M.H.R., M.M.H., M.I., S.A.M., S.A., S.P., M.S.I., M.A.F., K.A., A.U.S., M.K., M.A.; Study supervision: M.A., M.H.R. All authors contributed to the article and approved the submitted version.

## Acknowledgments

We sincerely thank Professor Dr. Md. Wares Uddin and Professor Dr. Ismat Ara Haider for granting permission and facilitating sample collection from the Department of Oral and Maxillofacial Surgery, Bangladesh Medical University (BMU), and Dhaka Dental College Hospital, respectively. We are also grateful to Dr. Pritimoy Das (PhD researcher, Federation University, Australia) for critically reviewing the manuscript prior to submission. In addition, we acknowledge BRiCM and Innoclin Research for their administrative and logistical support throughout the conduct of the study and manuscript preparation.

## Supporting information

S1 Checklist. STROBE reporting checklist for the case–control study.

## Notes

### Competing Interest Statement

The authors have declared no competing interest.

